# Denoising magnetic resonance spectroscopy data using anisotropic diffusion

**DOI:** 10.64898/2026.12.01.770539

**Authors:** Shreshtha Chaturvedi, Souvik Roy, Justin R. Singer, Anke Henning, Kimberly L. Chan

## Abstract

Signal denoising has emerged as a potential strategy to improve the sensitivity of in vivo magnetic resonance spectroscopy (MRS). Among existing denoising approaches, machine learning methods are widely used but can require lengthy training and introduce bias into metabolite measurements. To address this, we evaluate Perona–Malik (PM) anisotropic diffusion for denoising magnetic resonance spectroscopy datasets and compare its performance with a UNet model. PM and UNet were evaluated using simulated and in vivo non-edited MRS acquisitions at two different echo times (TEs). Simulations included additive, multiplicative, and combined additive–multiplicative noise, while in vivo spectra were obtained from healthy participants and glioma patients. Bias in estimated metabolite concentrations, normalized root-mean-square error (NRMSE), and apparent signal-to-noise ratio (SNR) were calculated to assess performance. In simulations, both methods yielded median biases below 6% and reductions in point-wise spectral NRMSE greater than 30% in short echo time simulations, with larger reductions for UNet. In vivo, the performance of PM was superior to that of UNet. PM reduced transient-wise NRMSE and increased apparent SNR by over 35%. UNet’s apparent SNR gains of over 55%, however, were accompanied by greater spectral error and bias. In the tumor short-TE spectra, bias was minimal for PM at 1% and moderate for UNet at 18%; PM also reduced NRMSE by 16.5%, whereas UNet increased it by 9.1%. Overall, PM showed more consistent agreement with reference spectra than UNet, particularly for tumor spectra acquired in vivo. These findings support PM as a potential addition to routine MRS processing pipelines.

## 1 Introduction

Magnetic resonance spectroscopy (MRS) is a non-invasive technique that allows for the in vivo assessment of biochemicals in the brain that are not accessible through traditional anatomical imaging. This is particularly valuable for assessing early changes in tumor aggressiveness before clear structural abnormalities become apparent. Despite its significant potential, however, its clinical utility has been limited by an inherently low sensitivity, resulting in a need for relatively large voxel sizes and long scan times. As such, signal denoising has emerged as a potential post-processing strategy to improve the sensitivity of MRS, which can then be leveraged to address these limitations without compromising measurement accuracy or reliability [42, 26, 1, 13].

Whether denoising MR spectra truly improves spectral measurements, however, remains an active area of investigation. Of the methods proposed to date, machine learning (ML)-based denoising methods, which learn a mapping from noisy to high-SNR spectra using architectures such as stacked autoencoders or convolutional U-Nets, have been the most commonly-explored [9, 25, 13]. A recent study, however, found that U-Nets trained on simulated spectra introduced biases into metabolite estimates and noise suppression was greatest in signal-free regions, although these findings were not evaluated in in vivo data [13]. Consequently, ML approaches show promise, but require very large amounts of training data, may require extensive training times, and generalize poorly when applied to data that differ from the training distribution.

Considering the limitations of these machine-learning-based methods, mathematical approaches that do not require substantial prior knowledge show special promise for computationally efficient denoising. Several mathematical approaches for denoising have been proposed, including Marchenko-Pastur principal component analysis[29], and Hankel-matrix low-rank denoising[19] . Although both of these methods were found to increase apparent spectral SNR, they also biased the estimates of low-concentration metabolites. Perona-Malik (PM) anisotropic diffusion [33] is a method originally developed for image processing [7, 2] that shows particular promise in addressing the limitations present in prior mathematical approaches to MRS denoising. This method performs an iterative nonlinear diffusion process that reduces small-amplitude fluctuations while limiting diffusion across large local gradients, thereby preserving sharp spectral features such as metabolite peaks. This property is attractive for denoising MR spectra, as effective denoising should suppress stochastic fluctuations without distorting lineshapes and other aspects of the underlying spectral structure. Additionally, PM-based approaches require the selection of only a few parameters and do not require training data, lengthy model optimization, or any explicit assumptions regarding noise characteristics.

These features make PM particularly appealing for denoising in vivo clinical MRS data where simulated training datasets representative of specific diseases and/or illness state may be limited, and noise characteristics may vary between acquisitions. Such noise variability may arise from structured, signal-dependent fluctuations (multiplicative noise) caused by physiological motion such as respiration or cardiac pulsation, B_0_ drift, and RF or receiver instabilities [17, 18, 10]. Noise variability may also be due to changes in additive thermal noise originating from electrical currents in conductive tissue and from resistive losses in the RF receive coil and receiver electronics [31].

As such, the aim of this work is two-fold: (1) to develop a denoising framework for MRS based on PM anisotropic diffusion [33] and (2) to compare its performance to a “UNet” denoiser, a previously introduced machine learning-based approach to denoise MRS data [13]. The PM threshold parameter *K*, which governs the extent of diffusion, was optimized on simulated data with additive and multiplicative noise characteristics. The performance of the optimized PM method was then evaluated on simulated data and in vivo data from healthy participants and tumor patients, and compared to that of UNet.

## 2 Materials and Methods

Unless otherwise stated, the region of interest (ROI) refers to the spectral range of [0.5,4.3] ppm, where most spectral features are expected to appear.

### 2.1 Denoising algorithms

#### 2.1.1 Perona-Malik anisotropic diffusion function (1D)

Perona-Malik (PM) anisotropic diffusion [33] is a nonlinear denoising method widely used in image processing and computer vision applications [41]. The PM method is governed by a nonlinear diffusion equation, whose numerical discretization updates each sample using local differences with neighboring samples. In the classical heat equation [15], diffusion produces smoothing by progressively reducing differences in intensity or amplitude between neighboring samples.

PM diffusion modifies this process by making the diffusion strength dependent on the local gradient. Small local gradients are treated as relatively homogeneous regions and are smoothed, whereas large local gradients reduce the diffusion coefficient and are therefore better preserved. Thus, PM anisotropic diffusion can reduce small-amplitude fluctuations associated with noise while limiting smoothing across sharp transitions.

In this work, we adopt a one-dimensional discrete form of PM anisotropic diffusion for MR spectral denoising. Each spectrum is represented in the frequency domain as a 1D complex vector, and diffusion is applied along the spectral sample index. At each iteration, forward and backward finite differences approximate the local gradients between neighboring spectral samples. These gradients are used to compute conductance terms that control the amount of smoothing between adjacent spectral points. As a result, relatively flat noisy regions can be smoothed while large local spectral transitions, such as metabolite peak features, are less strongly smoothed.

Specifically, let *u*(*x, t*) ∈ℂ denote the complex-valued frequency-domain signal at spectral location *x*∈ Ω ⊂ℝ and artificial diffusion time *t*, with the initial noisy spectrum given by *u*(*x*, 0) = *f* (*x*). The one-dimensional Perona–Malik anisotropic diffusion equation is written as

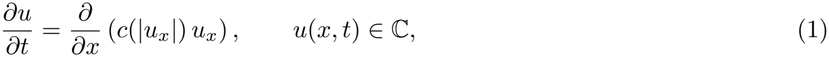

where *u*_*x*_ = *∂u/∂x* is generally complex-valued and |*u*_*x*_| denotes its magnitude. Thus, the diffusion coefficient *c*(|*u*_*x*_|) is real-valued and depends on the magnitude of the local spectral gradient, rather than on the complex gradient itself. The diffusion equation is supplemented with homogeneous Neumann boundary conditions,

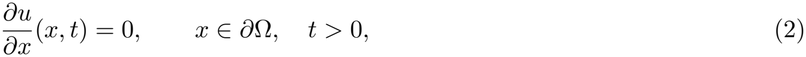

which correspond to zero diffusive flux through the boundaries of the spectral domain. Together with the initial condition, the PM problem is therefore given by

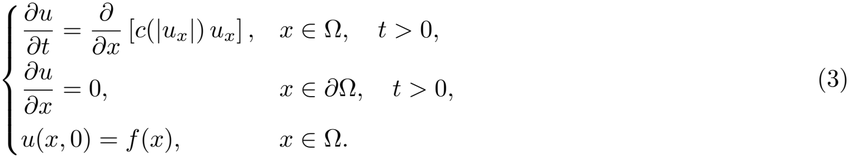

In the original Perona–Malik formulation, two commonly used diffusion coefficients are

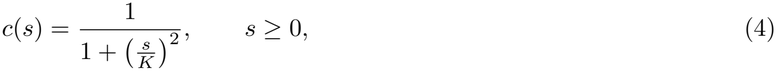

and

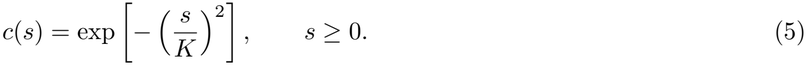

Here, *s* = |*u*_*x*_| denotes the magnitude of the local spectral gradient and *K >* 0 controls the sensitivity of the diffusion process to local spectral variations. In this work, we use the inverse-quadratic diffusion coefficient (Eq. (4)).

Figure 1 illustrates the behavior of this diffusion coefficient as a function of the gradient magnitude, *s* = |∇ *u* |, for different values of the threshold parameter *K*. Smaller values of *K* cause the diffusion coefficient to decay more rapidly, thereby reducing diffusion near sharp spectral variations, whereas larger values of *K* allow stronger smoothing over a wider range of gradient values.

**Figure 1:**
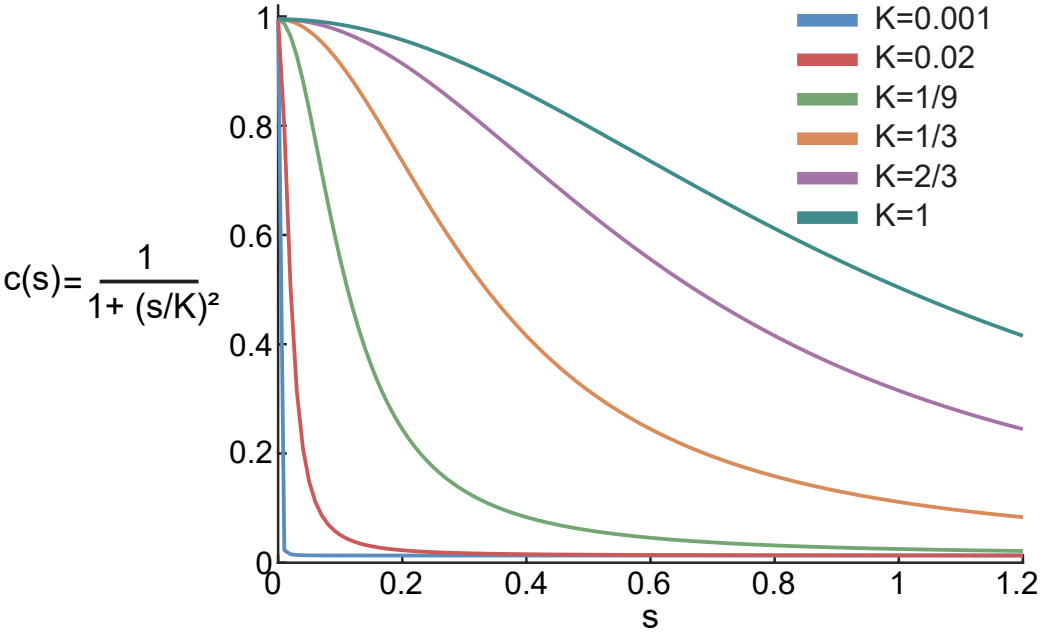
Perona-Malik diffusion coefficient 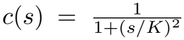 plotted as a function of the gradient magnitude *s* =|∇ *u* | for several different values of the parameter *K*, selected to span a broad range of diffusion behavior. Smaller values of *K* cause the diffusion coefficient to decrease more rapidly as the gradient magnitude increases, reducing smoothing near sharp changes in the signal. Larger values of *K* maintain stronger diffusion over a broader range of gradients, resulting in more overall smoothing.

##### Finite-difference scheme

To numerically solve the PM diffusion equation, the spectral and artificial diffusion-time variables are discretized using a finite-difference scheme. We solve Eq. (1) on the spectral grid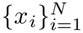, with uniform spacing

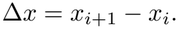

For numerical integration, let the artificial diffusion time be discretized as

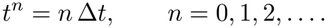

Let 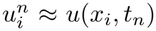 denote the numerical approximation to the complex-valued spectrum at spectral grid point *x*_*i*_ and artificial diffusion time *t*_*n*_, where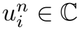. We define the forward and backward differences by

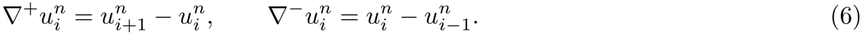

Here, 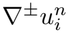 denote unscaled differences between adjacent spectral samples. The corresponding approximations to the spatial derivatives are

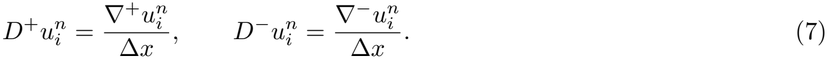

The Perona–Malik diffusion coefficients are evaluated from the magnitudes of the discrete spectral gradients as

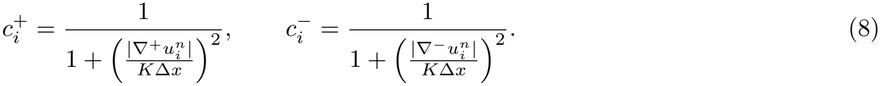

Using an explicit Euler discretization in artificial diffusion time, the PM numerical scheme is then given by

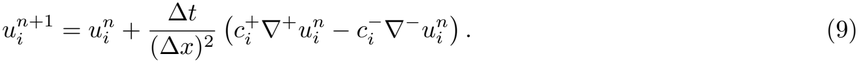

At the two endpoints of the spectral grid, the homogeneous Neumann condition is imposed by setting the outward spectral differences to zero. Thus,

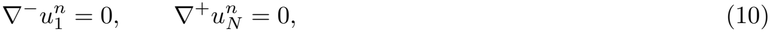

so that no artificial diffusion occurs across the boundaries of the spectral domain.

In the present implementation, the spectral sample index is used as the computational spatial coordinate, so that Δ*x* = 1. Therefore, the scaled and unscaled spectral differences coincide numerically, and Eq. (9) reduces directly to the update used in the implementation. Moreover, since the PM conductance satisfies

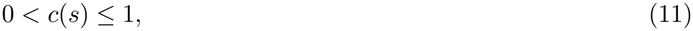

the maximum diffusion strength occurs in the limiting case *c*(*s*) = 1, for which the scheme reduces locally to the standard explicit finite-difference discretization of the one-dimensional heat equation. A sufficient stability condition for this limiting scheme is

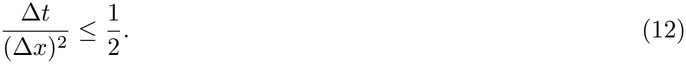

With Δ*x* = 1, this gives

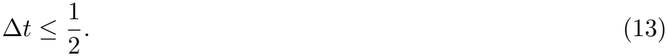

Accordingly, we use Δ*t* = 0.3, which satisfies this stability restriction and was used for all PM denoising experiments. Furthermore, the PM scheme is initialized using the noisy spectrum, 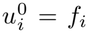 , and Eq. (9) is applied for a fixed number of iterations *N*_iter_. Thus, the final denoised spectrum is defined as

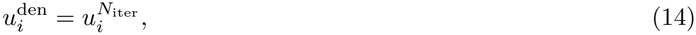

corresponding to a total artificial diffusion time

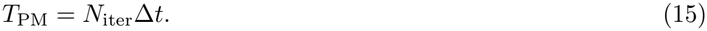

In all experiments, we used *N*_iter_ = 20 iterations. With Δ*t* = 0.3, this corresponds to a total artificial diffusion time of *T*_PM_ = 0.3*N*_iter_. The same number of iterations was used for all spectra.

##### *Optimizing PM threshold parameter* K

To determine the optimal value of *K* in Eq. (5), a parameter sweep was carried out across the simulated data sets. For each dataset, nine types of noise were considered with low, medium, or high SNR under additive, multiplicative, and combined additive-multiplicative noise.

The optimal value of *K* was selected by applying PM denoising to each of these data sets over a range of K-values, *K*∈ {0.001, 0.02, 1*/*9, 1*/*3, 2*/*3, 1 }, and selecting the K value that resulted in the greatest overall reduction in the normalized root mean squared error (NRMSE, relative to the ground-truth RMS) between the denoised spectra and ground-truth spectra within the ROI.

#### 2.1.2 UNet Denoising Network

A UNet denoising model following the architecture described by Dziadosz et al. [13] was implemented. This network operates directly on 1D complex spectra separated into real and imaginary channels and learns a mapping from noisy input spectra to noise-free output spectra. The model comprises an encoder-decoder architecture with skip connections and the encoder consists of fourteen 1D convolutional layers with batch normalization and ReLU activation. The decoder reconstructs the denoised spectrum while propagating high-level features through the skip connections. The network was trained using the Adam optimizer with MSE loss and early stopping based on validation loss. Hyperparameters were tuned using Keras Tuner, and training was performed using TensorFlow 2.3.0 (see [13] for more details). For this work, the same architecture used in [13] was retained using Keras (v3.13.2) with the TensorFlow backend (TensorFlow v2.20.0).

### 2.2 Datasets

The performance of the denoising methods was assessed on simulated and in vivo PRESS data acquired at two different echo times (TEs): 28.5 ms (short TE) and 64 ms (intermediate TE). The in vivo data were also acquired in two different participant populations; the short TE data were acquired in glioma patients, while the intermediate TE data were acquired from healthy adults.

#### 2.2.1 Simulated Data

All simulations were performed using FID-A [36] at a field strength of 3T using J-coupling constants and chemical shifts taken from literature [16, 5], a spectral width of 2 kHz, and PRESS localization. Spatially resolved metabolite signals with 8192 spectral points were generated over a 19 × 19 grid in the directions of the two refocusing pulses and summed up to obtain the final voxel-integrated spectra. Simulations were then apodized with 3-Hz exponential line broadening to form the metabolite basis set used for spectral fitting.

To train the UNet model, optimize the PM method, and validate both the PM and UNet methods, the simulated spectra were further processed to more closely mimic those found in vivo. For the TE = 28.5 ms simulations, a broad set of metabolites was included (Table 2). For the TE = 64 ms case, the same metabolites except for 2-hydroxyglutarate (2HG) and cystathionine (Cys) were included. These two metabolites were excluded as they are not detectable in the healthy human brain using 1H-MRS. The metabolite signals were then combined in the time domain as a weighted linear combination of their respective free induction decays (FID), with relative concentrations derived from prior literature in healthy adults and glioma patients (for 2HG and Cys) [30, 16, 27, 8, 37, 34, 4]. The concentrations used to scale the simulated data are provided in Table 2.

##### Generating additive, multiplicative, and combined noise

To capture a wide range of noise characteristics seen in practice [17, 18, 10], spectra were generated with three different types of noise: additive, multiplicative, and combined additive-multiplicative noise. In the additive case, a complex-valued Gaussian noise vector **n**_*a*_ was added to the ground-truth (noiseless) spectrum **s**_GT_ to obtain the noisy spectrum **s**_*a*_:

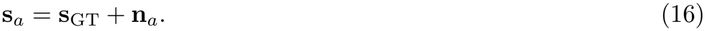

The real and imaginary components of **n**_*a*_ were drawn independently from zero-mean Gaussian distributions with standard deviation *σ*_*a*_. Smaller values of *σ*_*a*_ produced weaker perturbations and higher signal-to-noise ratio (SNR), whereas larger values produced stronger perturbations and lower SNR.

For the multiplicative case, a complex Gaussian noise vector **n**_*m*_ was drawn in the same manner. A pointwise multiplicative factor **m** was constructed, and the noisy spectrum **s**_*m*_ was obtained by elementwise multiplication:

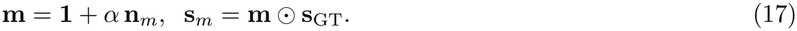

Here, *α* controls the multiplicative noise strength. Smaller values of *α* produced spectra with higher SNR, whereas larger values produced spectra with lower SNR. Since the perturbation is applied multiplicatively, the absolute deviation of the signal from the ground truth is dependent on the signal amplitude and is thus larger in regions where |**s**_GT_| is large, such as near prominent spectral peaks.

Finally, combined additive-multiplicative spectra were generated by pairing the corresponding values of *σ*_*a*_, *α*, and *σ*_*m*_, with new independent realizations of the additive and multiplicative noise terms. The combined noisy spectrum **s**_*am*_ was defined as

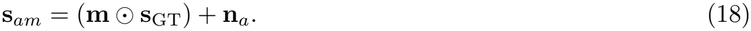

Thus, the total perturbation relative to the ground truth consisted of a signal-independent additive component and a signal-dependent multiplicative component.

##### Representative noise conditions for PM optimization and dataset generation for UNet

To first optimize the PM parameter *K*, we simulated 9 noise conditions varying the noise type (additive, multiplicative, and combined noise) and SNR (low, medium, and high). Three types of noise were added according to Equations (16), (17), and (18). To realistically vary the SNR of the simulated data, the in vivo tumor data were used as a reference. These data were acquired from large voxels (27 mL); therefore, the average spectral SNR of 147.3 was used as the desired high-SNR condition. Medium- and low-SNR conditions were then defined as one-half (≈ 74) and one-quarter of this value (≈ 37), respectively. These SNR conditions corresponded to voxels with volumes of 14 mL and 7 mL, respectively. The additive noise parameter *σ*_*a*_ was calibrated numerically to reproduce each target SNR within a 0.5% tolerance, whereas *α* and *σ*_*m*_ were selected empirically by visual comparison to produce degradation comparable to the additive-noise cases and the in vivo spectra. An additional exponential line broadening of 4 Hz was applied to all datasets to reach spectral linewidths of 7 Hz, consistent with excellent to adequate shim quality at 3T [21].

Thus, to generate additive noise, we used

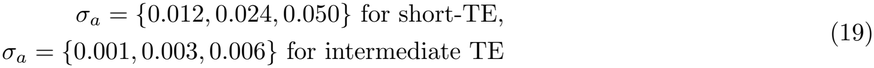

which corresponded to the high-, medium-, and low-SNR conditions, respectively. For the multiplicative noise simulations, we used

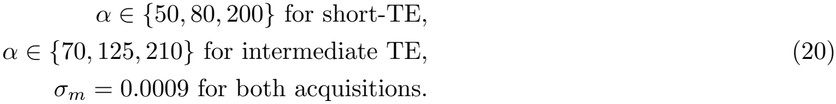

For the combined additive and multiplicative noise case, the corresponding values of *σ*_*a*_, *α*, and *σ*_*m*_ were retained. These resulted in nine noisy spectra for each acquisition.

This set was then extended to 30,000 spectra per acquisition for UNet training/validation/testing which comprised of 10,000 spectra with additive noise, 10,000 with multiplicative noise, and 10,000 with combined additive and multiplicative noise, generated using the noise models in Eqs. (16), (17), and (18). The SNR, line broadening, and metabolite concentrations were all randomly varied. To randomly generate low, medium, and high SNR simulations, the noise parameters were randomly sampled between the lower and upper bounds of their ranges in Eqs. (19) and (20). Exponential line broadening were also varied between 4 and 7 Hz across simulations, on top of the inherent 3 Hz line broadening already present in the basis spectra. This process resulted in effective linewidths of 7 - 10 Hz. To reflect the variability observed in the in vivo data, metabolite concentration weights were randomized between 0 and 2 times their original values. The resulting datasets were then divided into training, validation, and test sets using an 80%*/*10%*/*10% split, corresponding to 24,000 training, 3,000 validation, and 3,000 test spectra, respectively. Training the UNet models with these simulations required approximately 20 h for the short-TE data and 15.8 h for the intermediate-TE data.

The training strategy for UNet in [13] was extended in several ways. Unlike the original implementation, which used spectra truncated to 1024 points, our model was trained on the full spectrum, allowing the network to learn features across the entire spectral range. Furthermore, the original implementation used 20,000 simulated spectra and considered only additive white Gaussian noise. However, as mentioned earlier, MRS data can contain both signal-independent and signal-dependent noise. Therefore, additive, multiplicative, and combined additive and multiplicative noise were included in our 30,000 simulated spectra to expose the network to a broader range of noise characteristics.

### 2.2.2 In Vivo Data

All in vivo data were acquired on a Philips Achieva 3T system equipped with a 32-channel receive head coil. MRS acquisitions used second-order projection-based auto-shimming and VAPOR water suppression. Other shared acquisition parameters included a repetition time of 2 s, a spectral width of 2 kHz, 2048 sampling points, and a 3 × 3 × 3 cm^3^ voxel (27 mL). All participants provided written informed consent under a protocol approved by the local Institutional Review Board. Linewidths of the spectra were estimated as the full width at half max of the Creatine (Cr) peak at 3.0 ppm.

Short-TE PRESS data were acquired in 15 patients who had lesions consistent with a glioma (5 female, 10 male; age 43.1 ± 15.4 years) and the placement of the voxel varied depending on the tumor location. The location of the tumor was identified from the FLAIR image acquired with a 240 × 240 mm^2^ field of view and a 216 × 216 acquisition matrix, corresponding to a nominal in-plane resolution of 1.11 × 1.11 mm^2^. Additional acquisition parameters included a TE of 28.5 ms and 128 transients.

Intermediate-TE MEGA-PRESS data were acquired in the occipital cortex of six healthy adults (2 female, 4 male; age 25.8 ± 4 years). Additional acquisition parameters included a TE = 64 ms, an edit-ON/edit-OFF of 1.9/7.5 ppm, and 15 ms editing pulses. Of the 352 MEGA-PRESS transients acquired per subject, only the 176 edit-OFF transients were retained for analysis on the unedited data.

The mean spectral linewidths for both echo times were at excellent to adequate shim quality at 3 T [21], detailed linewidth and SNR measurements are reported in supplementary Table **??**. Data were preprocessed using Gannet 3.1 [14] with HLSVD water filtering and retrospective time-domain frequency and phase correction [32].

### 2.3 Metrics to evaluate performance

We calculated several metrics to assess the fidelity of spectral reconstruction. Since true ground truth metabolite levels are unavailable for in vivo data, the average of all acquired transients for each subject was used as the best available approximation of the ground truth and served as the reference spectrum.

#### Normalized root mean squared error (NRMSE) and apparent signal-to-noise ratio (SNR)

Let **y**_GT_ ∈ ℝ ^*N*^ denote the ground-truth or reference spectral samples and let **y** ∈ ℝ ^*N*^ denote the corresponding samples from the spectrum being evaluated (noisy or denoised). The NRMSE was computed as the root mean squared deviation between **y** and **y**_GT_, normalized by the root mean squared magnitude of the ground truth:

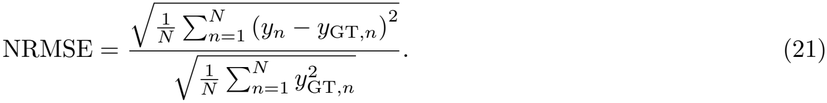

We report NRMSE as a percentage (i.e., 100 × NRMSE). In this study, the apparent SNR before and after denoising was calculated as the maximum of the real part of the N-acetylaspartate (NAA) peak at 2.0 ppm divided by the standard deviation of the noise from 10 to 12 ppm.

#### Assessment of bias introduced by denoising

For both simulated and in vivo data, bias was quantified from the slope of a robust linear regression between condition-specific measurements, *y*^*d*^, and their corresponding reference measurements, *x*:

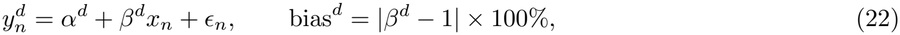

where *d* ∈ {Noisy, PM denoised, UNet denoised}. A slope of unity indicates preservation of the reference values after accounting for a constant offset, whereas increasing deviation from unity indicates greater bias.

##### Simulations

The 3000 simulated test spectra described in Section 2.1.2, along with their corresponding ground-truth spectra, were fitted using ProFit-1D [3]. For each metabolite, the regression was performed across test cases, with *x* representing the ProFit estimate obtained from the ground-truth spectrum and *y*^*d*^ the estimate obtained from the corresponding noisy or denoised spectrum.

##### In vivo

The regression was performed separately for each subject and condition by pooling all spectral points within the ROI across individual transients. Here, *x* represented the intensity at a given spectral location in the subject’s reference spectrum, and *y*^*d*^ represented the intensity at the corresponding location in an individual transient. The resulting subject-wise biases were summarized by their median.

#### Statistical Analyses

Pairwise differences in NRMSE, SNR, and spectral bias between the noisy, PM-denoised, and UNet-denoised spectra, were evaluated using paired Wilcoxon signed-rank tests. Statistical significance was assessed using a thresholds of *p <* 0.05.

## 3 Results

### 3.1 Optimal value of the PM parameter K

Figure 2(A) illustrates the NRMSE values across both echo times, for each of the three noise types. The NRMSE was lowest at *K* = 1*/*3 ≈ 0.33 for the multiplicative and combined additive + multiplicative noise cases and at *K* = 0.001 for the additive-noise case. At *K* = 1*/*3 it can also be seen that the simulated spectra across all three noise cases become visibly less noisy, and the corresponding residuals relative to the ground truth are largely reduced. As *K* = 1*/*3 provided the best overall denoising performance in two out of the three noise cases (Fig. 2(A)), it was selected as the fixed PM threshold parameter for all subsequent simulated and in vivo analyses.

**Figure 2:**
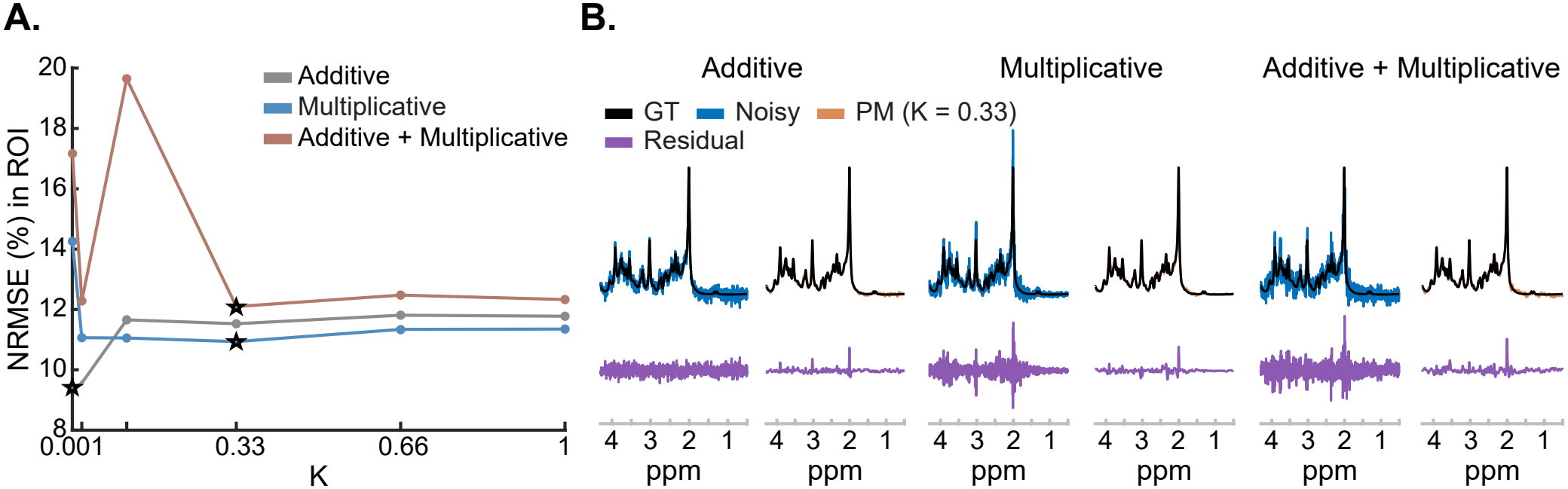
Selection of the PM threshold parameter *K*. **(A.)** Mean PM-denoising NRMSE plotted against several values of *K*. The NRMSE was computed separately for each noise type by averaging across the three simulated SNR levels and both echo times. Additive noise favored a lower *K* = 0.001, however, *K* = 1*/*3 provided the best performance for two of the three noise conditions (multiplicative and combined noise) and was therefore selected for subsequent analyses. **(B.)** Illustration of PM denoising at *K* = 1*/*3 for representative low-SNR, short-TE spectra simulated with additive, multiplicative, and combined additive + multiplicative noise.

### 3.2 Denoising performance on simulated data

Applying the resulting PM denoising method with *K* = 1*/*3 to denoise a set of nine simulated spectra with three different SNR levels, it can be seen that regardless of the SNR level or noise type, the visual appearance of the spectra improves substantially while preserving the overall multiplet shape and spectral structure (Fig. 3 (A)). This improvement can also be seen in the spectral residuals. In general, the residuals between the denoised and ground truth spectra are smaller than the residuals between the noisy and ground truth spectra, although some structure can be seen in the residual, particularly at regions corresponding to the large creatine (Cr) and N-acetylaspartate (NAA) singlets at 3.0 ppm and 2.0 ppm, respectively. Across all noise cases, increases in apparent SNR ranging from 143% to 218% can be seen (Fig. 3 (B), upper panel). However, it can be seen from the NRMSE, a measure of spectral estimation error, (Fig. 3 (B), lower panel) that spectral error decreased moderately for the multiplicative noise and additive + multiplicative noise cases, with reductions in NRMSE ranging from 21% to 36% relative to the noisy spectra. Conversely, mixed findings were found for the additive-noise case, with a slight decrease in NRMSE of 8% for the short-TE spectra but an increase in NRMSE of 29% for the intermediate-TE spectra.

**Figure 3:**
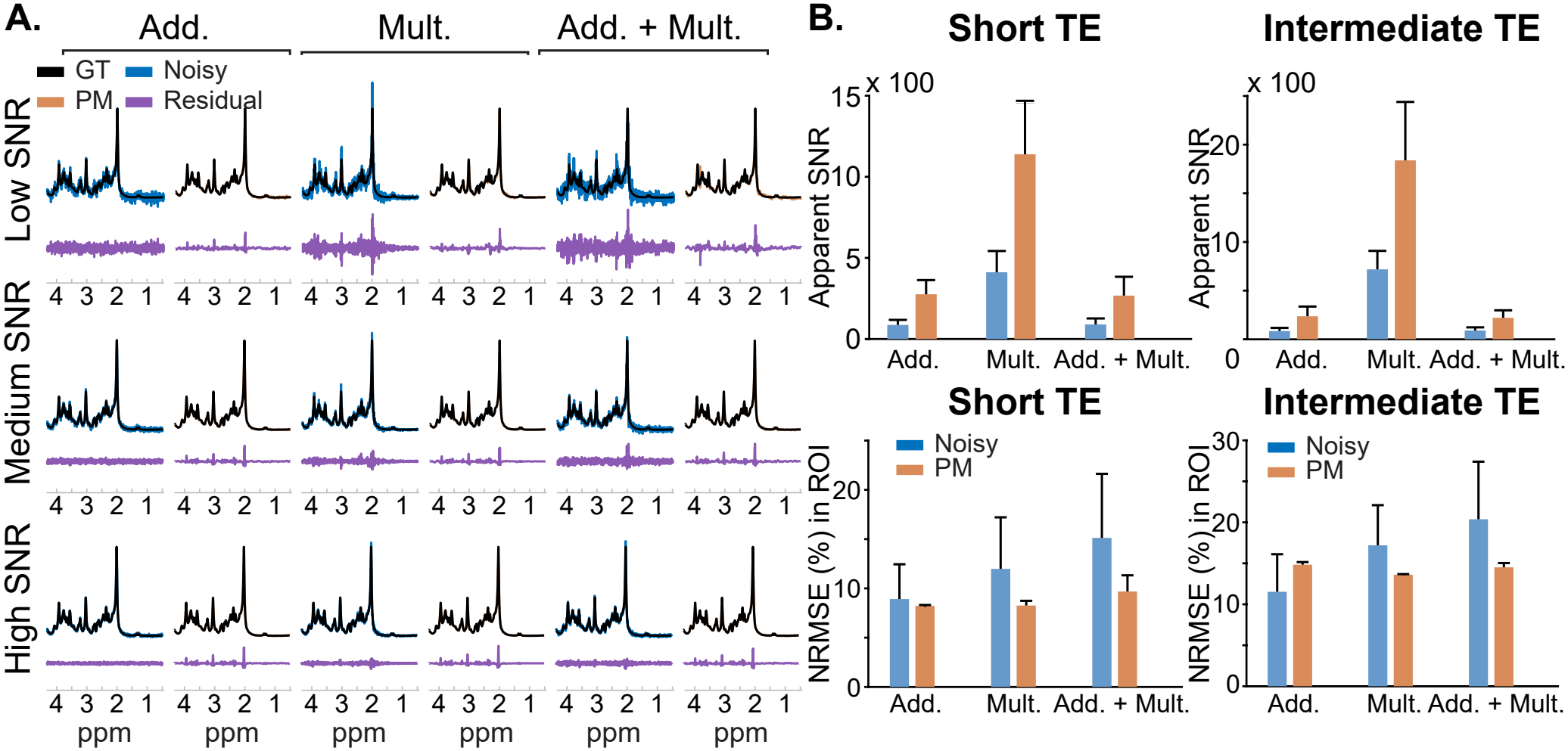
PM denoising on nine representative spectra simulated with varying noise and SNR types. (**A**.) Illustration of noisy and PM denoised spectra for short TE consisting of additive, multiplicative, and combined additive + multiplicative noise, under low, medium and high SNR conditions. The residuals in the denoised spectra are smaller than those of noisy spectra in general although some structure is seen around prominent peaks such as Cr (3.0 ppm) and NAA (2.0 ppm). (**B**.) Quantification of the PM denoising performance across the nine representative spectra for both echo times via NRMSE and Apparent SNR. Spectral error improved consistently only for the multiplicative noise and additive + multiplicative noise cases, even though increases in apparent SNR was seen across all noise cases for both echo times.

To compare the performance of PM relative to UNet, both PM and UNet were used to denoise the 3000 test cases obtained from the training–validation–test split described in Section 2.1.2. Figure 4 shows a PM vs UNet denoised spectra, NRMSE values, and apparent SNR values resulting from this comparison. Figure 4(A) shows representative simulated spectra before and after denoising. Here, it can be seen that both PM and UNet resulted in denoised spectra that preserved the multiplets and overall shape of the original spectra while visibly reducing noise. However, it can also be seen here that UNet produced spectra that more closely matched the ground truth spectra than PM and resulted in smaller residuals than PM at both TEs. Consistent with these qualitative observations, UNet achieved substantially greater reductions in spectral NRMSE and larger improvements in apparent SNR than PM at both echo times 4(B). PM also reduced the NRMSE by 32% for the short TE data and 9% for the intermediate TE data relative to the noisy spectra, whereas UNet reduced it by 82% for both TEs. UNet produced significantly lower NRMSE than both the noisy input and PM (all *p <* 0.001), whereas PM reduced the NRMSE only in the short TE data (*p <* 0.001). The increase in apparent SNR was significant for both PM and UNet (all *p <* 0.001); however, UNet denoising resulted in greater increases in apparent SNR of 1259% - 1474% while PM resulted in more moderate increases in apparent SNR of 188% - 237%.

**Figure 4:**
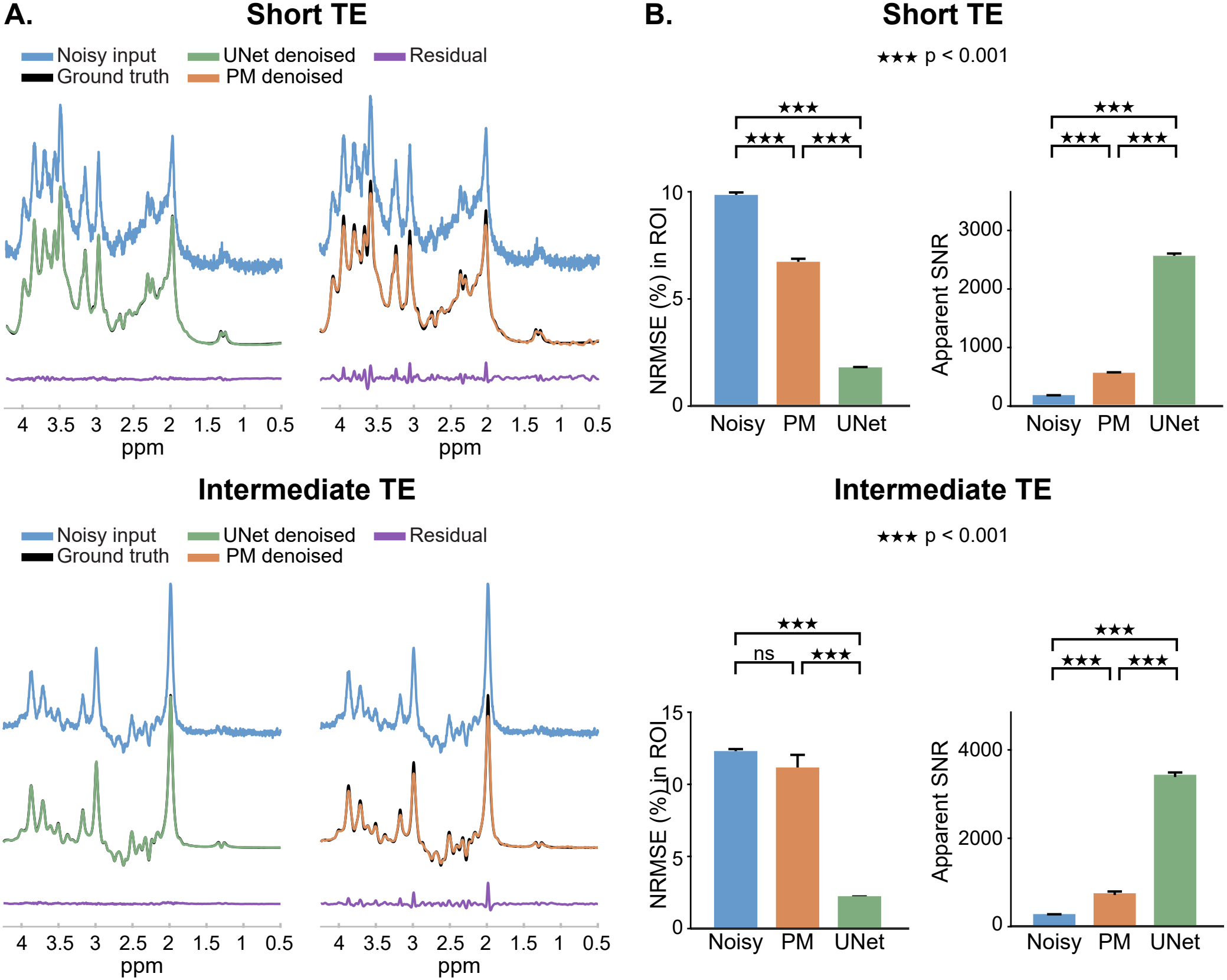
Illustration of UNet and PM denoising, and subsequent quantitative analysis via NRMSE and apparent SNR in 3000 simulated test cases. **(A.)** Sample simulated MRS spectra demonstrating denoising performance for short TE and intermediate TE. Both PM and UNet preserved the overall spectral shape and visibly reduced noise, with UNet better preserving metabolite peaks and exhibiting lower residual noise than PM. **(B.)** Quantitative comparison of the noisy input, PM-denoised spectra, and UNet-denoised spectra across the 3000 simulated test cases for each echo time. UNet produced significantly lower NRMSE and higher apparent SNR than both the noisy input and PM at both echo times. PM significantly reduced NRMSE at short TE, but not at intermediate TE, and significantly increased apparent SNR at both echo times.

Figure 5 (A) shows representative ProFit [3] fits to a the ground-truth simulated short-TE spectrum (left), its noisy realization (left middle), and corresponding PM (right middle) and UNet (right) denoised spectra. Overall, the fitted metabolite profiles appear similar across all four spectra. Figure 5 (B) shows representative robust linear regression fits to the ProFit metabolite estimates from which bias metrics were computed using the procedure described in Section 2.3. Two metabolites are chosen for illustration purposes: a low concentration metabolite, gamma-aminobutyric acid (GABA) and a high concentration metabolite, N-acetylaspartate (NAA). The regression slopes (*β*) for both noisy and denoised cases were closer to unity for NAA across both TEs, indicating a lower bias compared to that of GABA for which *β* was further away from the ideal slope of 1. Table 1 shows the bias estimates for all fitted metabolites. Both PM and UNet methods introduced small biases with median bias values less than 6% across both TEs. These biases were higher than those introduced by the noisy data which had median bias values less than 3%. Bias values were also somewhat higher for PM than UNet with median biases of 4.9% -5.8% for PM and 2.0%-4.7% for UNet. The highest quantification biases were also found for lower-concentration metabolites such as Tau, Gln, Gaba, which had biases of 0.3% - 24.2%, compared to higher concentration metabolites such as Glu, NAA, and Ins, which had biases of 0% - 6.2% across both TEs in all noise conditions.

**Table 1:** Bias (%) in ProFit metabolite concentration estimates at short and intermediate TE.

| **Metabolite** | **Short TE** |  |  | **Intermediate TE** |  |  |
|  | **Noisy** | **PM** | **UNet** | **Noisy** | **PM** | **UNet** |
|---|---|---|---|---|---|---|
| bHG | 10.8 | 14.9 | 11.1 | N/A | N/A | N/A |
| Asp | 0.4 | 3.8 | 1.3 | 1.0 | 3.6 | 1.4 |
| Cr | 0.2 | 1.0 | 0.1 | 0.2 | 2.0 | 0.7 |
| Cyst | 12.2 | 15.9 | 5.8 | N/A | N/A | N/A |
| GABA | 6.0 | 13.3 | 16.3 | 11.5 | 24.2 | 21.4 |
| Glc | 1.2 | 3.0 | 4.7 | 2.9 | 12.7 | 4.7 |
| Gln | 0.8 | 3.7 | 0.3 | 0.6 | 4.2 | 0.9 |
| Glu | 0.3 | 1.5 | 0.8 | 0.7 | 6.2 | 0.9 |
| Gly | 11.8 | 16.9 | 12.8 | 0.1 | 2.3 | 1.2 |
| GPC | 2.8 | 5.8 | 3.7 | 1.2 | 4.7 | 2.1 |
| GSH | 0.6 | 2.7 | 4.6 | 0.4 | 5.0 | 2.0 |
| Ins | 1.3 | 5.7 | 2.6 | 0.8 | 2.7 | 1.5 |
| Lac | 2.7 | 4.7 | 0.4 | 3.4 | 9.0 | 3.7 |
| NAA | 0.2 | 0.0 | 0.1 | 0.1 | 2.2 | 0.2 |
| NAAG | 3.2 | 10.4 | 6.5 | 1.2 | 16.6 | 5.7 |
| PCh | 9.1 | 17.9 | 16.5 | 5.4 | 16.2 | 19.3 |
| PCr | 14.6 | 11.4 | 10.6 | 0.6 | 1.8 | 1.0 |
| Scy | 43.4 | 36.8 | 33.0 | 34.5 | 59.9 | 20.9 |
| PE | 3.1 | 0.1 | 10.7 | 2.3 | 0.2 | 2.9 |
| Tau | 4.7 | 8.5 | 4.0 | 9.6 | 11.3 | 7.0 |

**Figure 5:**
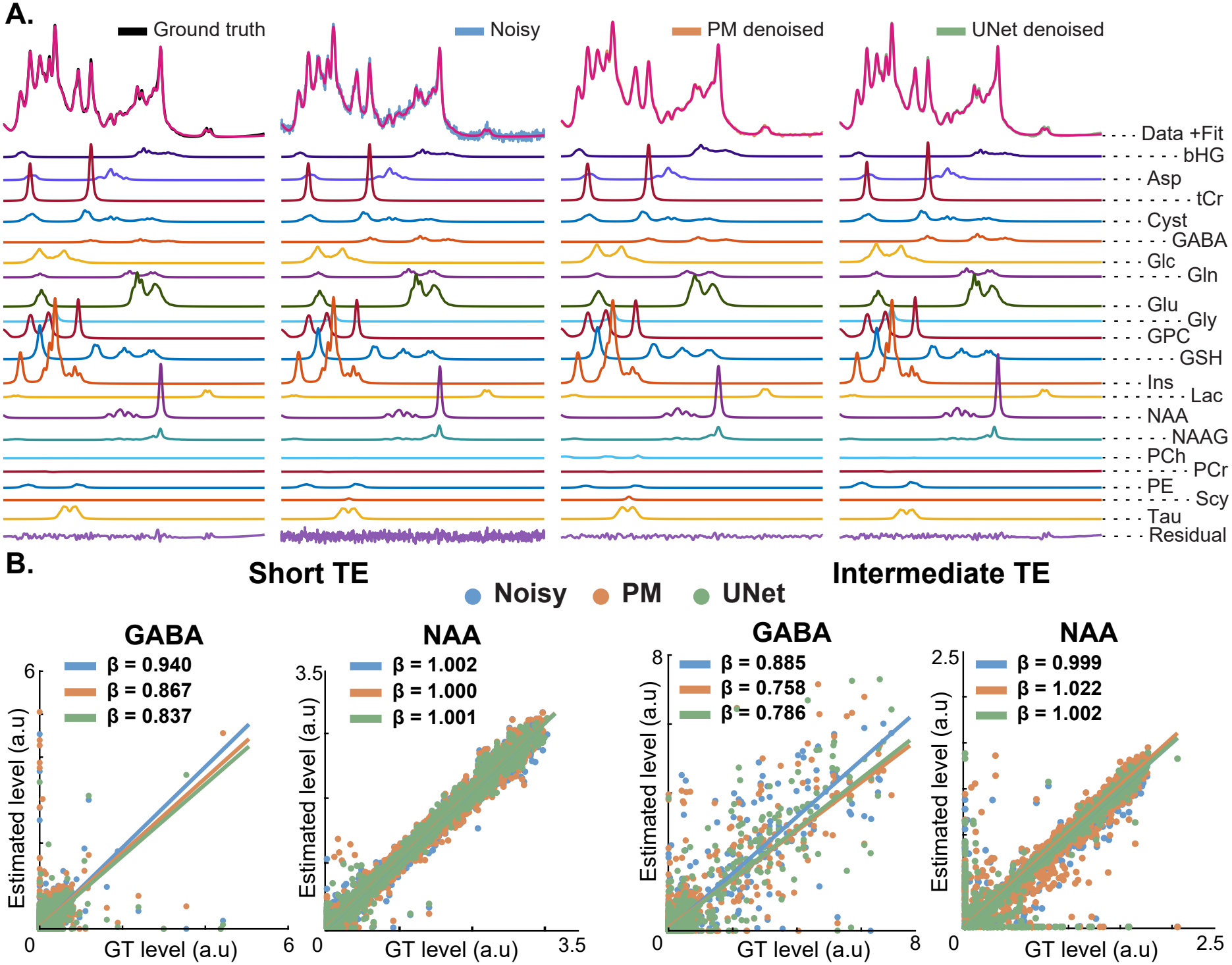
Representative ProFit fits and robust linear regression slopes for selected metabolites in simulated data. **(A.)** ProFit fits of noisy and corresponding denoised short-TE spectra. **(B.)** Robust linear regression slopes (***β***) for a low-concentration metabolite (GABA) and a high-concentration metabolite (NAA) at short and intermediate TEs. Slopes for NAA were close to unity, whereas those for GABA showed greater deviations. This pattern was also evident in the complete set of bias estimates (Table 1), with lower-concentration metabolites such as Tau, Gln, and GABA generally exhibiting greater bias than higher-concentration metabolites such as Glu, NAA, and Ins.

## 4 Denoising performance *in vivo*

Figure 6 (A) shows representative in vivo short TE spectra taken from a glioma patient (top) and in vivo intermediate TE spectra taken from a healthy participant (bottom). Both were obtained from the voxels in the occipital lobe, as shown on the FLAIR image on the left. Each noisy spectrum displayed on the right is a single transient (one TR) and thus has relatively low SNR of 28 for the short TE data and 50 for the intermediate TE data. Relative to the original noisy spectra, both the PM and UNet methods resulted in reduced noise and improved spectral appearances. Although both PM and UNet improved spectral appearances, PM resulted in denoised short TE spectra that more closely matched the reference spectra calculated from all transients, relative to UNet (Fig. 6 (A), top). This is also reflected in the resulting residuals between the reference and denoised spectra, which are larger and show more spectral structure in UNet denoised vs. PM denoised. Similarly, PM resulted in denoised intermediate TE spectra that more closely matched the reference spectra relative to UNet, although this difference was less pronounced than what was found in the short TE data taken from glioma patients (Fig. 6 (A), bottom). The improvement in spectral appearance was quantified in Figure 6 (B), where it can be seen that both PM and UNet increased the apparent SNR by more than 35%. UNet showed greater improvements in apparent SNR relative to PM with apparent SNR increases of 56 − 583% for UNet vs. apparent SNR increases of 36− 43% for PM across both data sets (*p <* 0.001).

**Figure 6:**
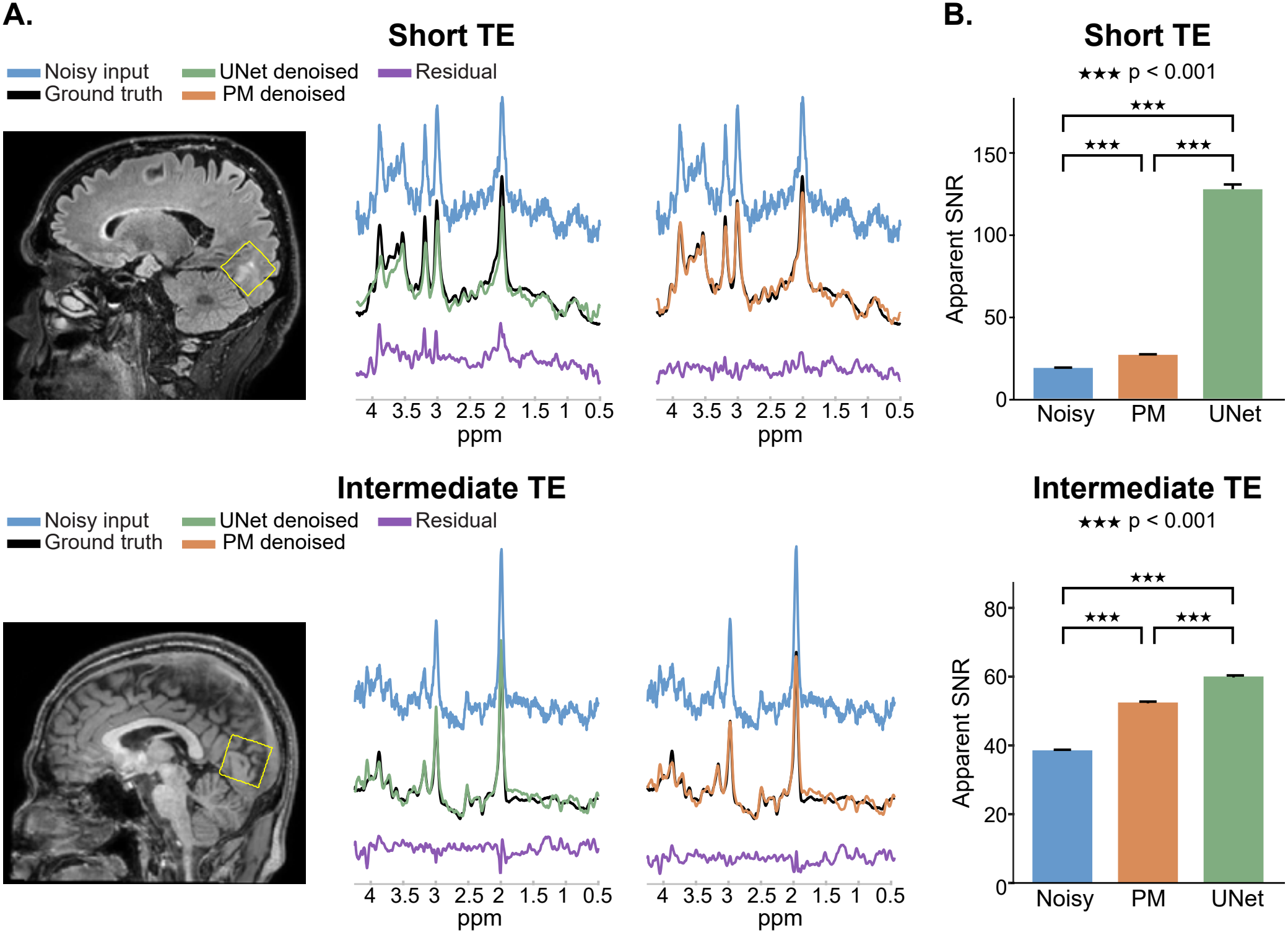
Representative *in vivo* spectra from the occipital lobe, and apparent SNR for short-TE tumor data (top row) and intermediate-TE healthy data (bottom row). (**A**.) Illustration of UNet vs PM denoised spectra obtained from two participants. Larger residuals can be seen for the UNet denoised spectra, especially for the short TE tumor case. PM on the other hand performs more consistently and has lower residuals across both echo times. (**B**.) Apparent SNR for noisy, PM-denoised, and UNet-denoised spectra. UNet produced a larger apparent SNR increase at both echo times; however, the accompanying figure on the left and quantitative analyses later show that this did not consistently translate into improved spectral fidelity, particularly at short TE. In contrast, PM provided more moderate SNR gains but better preserved agreement with the reference spectra.

The similarity between the noisy/denoised spectral transients and the reference spectra was also evaluated. Figure 7 (A) shows NRMSE traces across all transients for short-TE data acquired from glioma patients (left) and intermediate-TE acquired from healthy participants (right). Lines show the median transient-wise NRMSE across subjects, with shaded regions indicating inter-subject variability. In both the short-TE and intermediate-TE datasets, it can be seen that the PM denoising method resulted in reduced error (NRMSE values) relative to that of the noisy spectra across all transients. Conversely, UNet resulted in increased NRMSE values across almost all transients for the short TE data. While UNet resulted in reduced NRMSE values for the intermediate TE data across all transients, this reduction in error was less than what was found for the PM method. Quantification of the transient-wise NRMSE across all participants for each TE is shown in Figure 7 (B). Here, it can be seen that for the short-TE glioma data, PM denoising reduced NRMSE by 16.6% relative to that of the noisy spectra, whereas UNet denoising actually increased the NRMSE by 9.1% relative to the noisy spectra. For the intermediate-TE data, both the PM and UNet methods reduced NRMSE values relative to the noisy spectra by 13.5% and 11.2%, respectively; the reduction in NRMSE was slightly more for PM relative to UNet, however. An example spectral point-wise bias estimation from a linear regression (robust-fit) across all transients is shown for a healthy participant in 7 (C). UNet exhibits greater bias in the densely populated low values than PM does at higher values, resulting in a higher robust-fit bias estimate for U-Net. Bias values across all participants are shown in 7 (D) for both PM and UNet denoising methods. While PM introduced a bias into the spectra, this bias was small at 1.3% for the short TE data and 3.3% for the intermediate-TE data. Conversely, UNet introduced a substantial bias into the spectra at 17.7% for the short TE data and 5.8% for the intermediate TE data. All differences in NRMSE and bias values were found to be statistically significant with *p <* 0.05.

**Figure 7:**
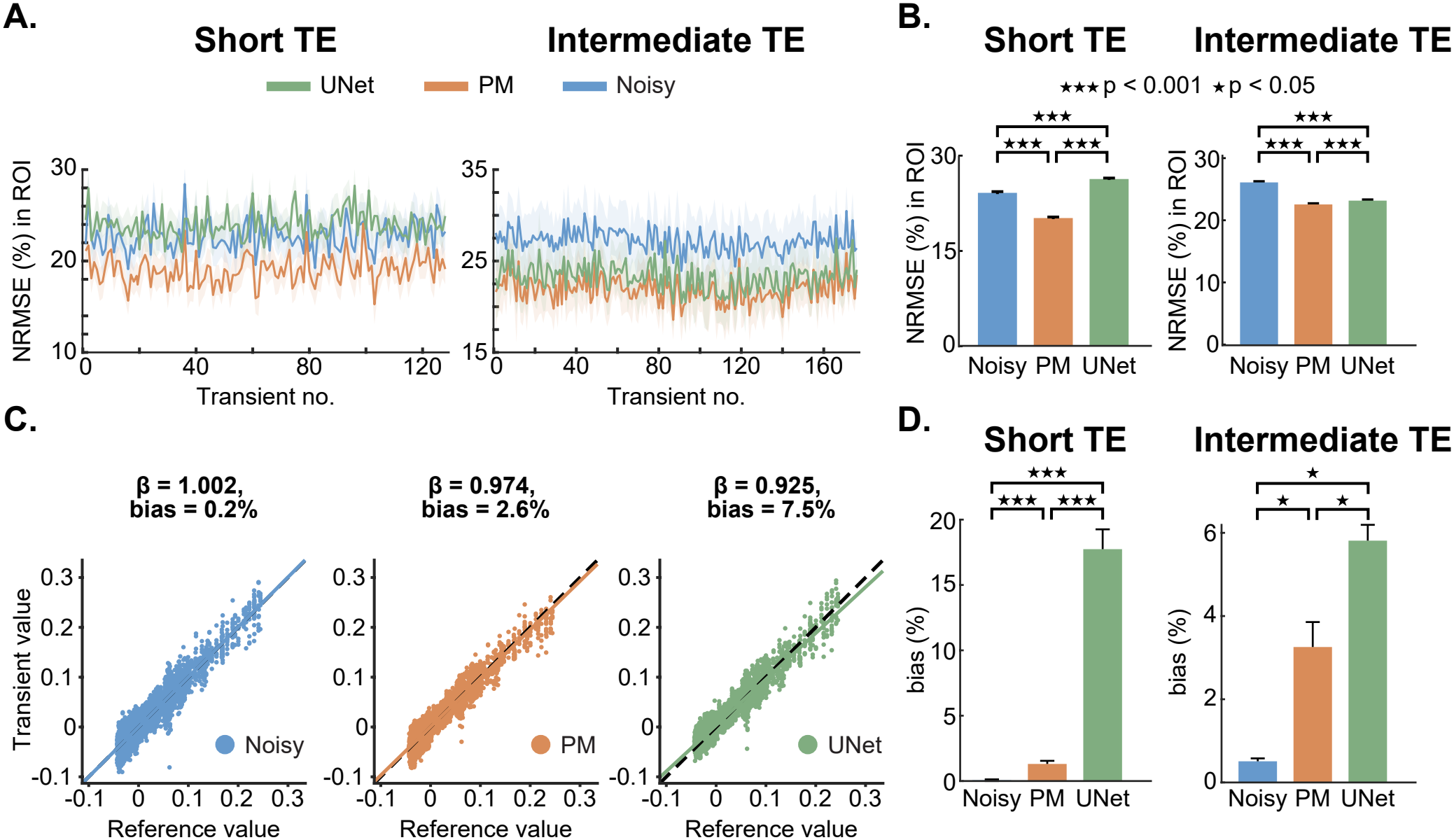
NRMSE and bias after *in vivo* denoising. **(A.)** Transient-wise median ROI NRMSE across short TE and intermediate TE subjects. PM denoising reduced error across all transients for both TEs, whereas the U-Net increased error for nearly all transients in the short-TE datasets. **(B.)** Pooled ROI NRMSE across all subjects and transients. **(C.)** Example spectral bias estimation in one participant using robust linear regression. UNet exhibits greater bias in the densely populated low reference value region than PM does at higher reference values, resulting in a higher robust-fit bias estimate for U-Net. **(D.)** Bias across subjects. At short TE, PM reduced the NRMSE of noisy data with only modest bias, whereas UNet increased NRMSE and introduced substantially greater bias. At intermediate TE, both methods reduced NRMSE, although PM provided a slightly greater reduction and lower bias than UNet.

## 5 Discussion

In this study, we evaluated Perona-Malik (PM) anisotropic diffusion as a mathematical, training-free denoising approach for magnetic resonance spectroscopy (MRS) and compared its performance to the machine-learning-based UNet method across simulated and in vivo datasets. In simulations, PM substantially improved spectral fidelity and increased apparent SNR while largely preserving metabolite signal intensities. Although UNet demonstrated superior performance on simulated data, its performance on the in vivo tumor data was poor and introduced greater measurement bias. In contrast, PM showed more consistent performance across the simulated and in vivo datasets and provided effective denoising of the tumor spectra. Overall, these findings suggest that PM denoising of 1H-MRS data effectively suppresses noise while preserving metabolite information. To the best of our knowledge, this work represents the first evaluation of PM anisotropic diffusion for denoising MRS, in both simulated and in vivo datasets.

MRS provides a non-invasive means of measuring metabolite concentrations in vivo and is therefore highly valuable for probing tissue biochemistry. However, its broader clinical utility remains limited by the intrinsically low SNR of metabolite signals. A conventional strategy for improving SNR is signal averaging; however, this approach is relatively time-inefficient because SNR increases only with the square root of the number of averages [12]. For example, extending a 10-minute acquisition to 20 minutes doubles the number of averages but increases the SNR by only a factor of 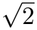, corresponding to an improvement of approximately 41% despite a 100% increase in acquisition time. [12] this additional acquisition time could instead be allocated to acquire additional MRS data from another brain region or information from other imaging modalities such as functional or diffusion MRI scans. This gain in spectral sensitivity could also be traded off for smaller voxels, which suffer from low SNR, but are highly desirable for clinical and applied studies, as it reduces partial volume effects and enables greater spatial specificity across the brain which is composed of many functionally-distinct regions.

Several denoising approaches for MR spectra have been investigated, including deep-learning-based models [25, 13, 40, 9, 39, 24], wavelet-based methods [28, 20, 6], low-rank and principal-component approaches [19, 29]. Despite these developments, denoising has yet to become a universally adopted component of MRS processing pipelines. One possible explanation is that improvements in spectral appearance or apparent SNR do not necessarily translate into improved metabolite measurements. For example, prior work have shown that although deep-learning denoising can produce visually appealing spectra, they introduce bias into downstream metabolite estimates [13]. Similarly, a key limitation of principal component–based approaches such as Marchenko–Pastur principal component analysis (MP-PCA) denoising is the assumption of additive, uncorrelated Gaussian noise with uniform variance[17, 29] [29, 18, 35]. Such methods work particularly well when the signal has a clear low-rank structure and noise can be separated into lower-energy components.

Practical MR measurements, however, have been shown to be governed by more complicated noise behavior and cannot always be assumed to be purely additive or signal-independent. Environmental and instrumental fluctuations, such as *B*_0_ instability, RF pulse amplitude or phase variation, detection-circuit instability, temperature fluctuation, and mechanical vibration, can generate multiplicative noise that scales with the signal [18]. This issue is well recognized in functional MRI (fMRI), where physiological noise has been shown to be signal dependent [23]. In MRS, physiological motion, including cardiac and respiratory motion, and temperature changes in electronics have also been found to introduce structured noise [11, 18, 22]. Therefore, evaluating denoising performance across additive, multiplicative, and combined noise conditions provides a more realistic assessment of how robust a method may be when applied to in vivo data. Consistent with this motivation, quantification of simulated data using three different noise types in this study showed little benefit from PM denoising under purely additive noise, whereas improvements were observed when multiplicative noise was present, either alone or in combination with additive noise.

Of the currently available denoising methods, machine-learning-based approaches have been particularly attractive because they can learn complex nonlinear mappings from both low- and high SNR data. However, their use in MRS raises several practical concerns. Training deep-learning models can be computationally expensive - training the two UNet models used for this study required a prolonged training time of over 35 hours. Additionally, the performance of the models is strongly dependent on how well the training data represents the data they are applied to. Simulated spectra may not fully capture the variability present in in vivo acquisitions, including sequence- and scanner-specific effects, subject motion, magnetic field inhomogeneity, and pathology-dependent metabolite patterns. This potential barrier to clinical translation has also been noted in prior deep-learning MRS studies [38]. A similar limitation was observed in the present study where it was found that UNet demonstrated poorer performance relative to PM, especially when denoising tumor spectra, despite a substantial increase in apparent SNR that exceeded that of PM. This is likely due to two factors. Firstly, the training dataset may not have adequately represented the metabolic and spectral heterogeneity encountered in tumors. Secondly, although multiplicative noise was incorporated during training, the simulated noise model may not have fully captured the complex noise characteristics and acquisition-related artifacts present in the in vivo data. The former of these two issues is especially relevant for clinical studies in general, where the spectral appearance can differ substantially between patients due to disease-related processes and illness states, making it difficult to generate simulations that fully span the biological variability encountered in practice. Unlike supervised deep-learning approaches, the PM denoising method proposed here does not require a training dataset, noise assumptions, or long model-optimization periods, making it particularly appealing for applications where representative training data are scarce, such as the tumor data set evaluated here.

Despite the poorer performance of UNet on the in vivo data, our results suggest that under simulated conditions that closely matched the training distribution, UNet learned an effective mapping between the noisy and ground truth spectra, significantly reducing NRMSE and increasing apparent SNR. These findings diverge partially from those of Dziadosz et al. [13] who reported visual improvement in spectral appearance with UNet denoising, but found that noise suppression was greatest in the signal-free regions and that metabolite estimates exhibited substantial concentration-dependent biases. Several methodological differences may have contributed to the stronger simulated performance observed in the present study. While the original 1D UNet was developed using 20,000 simulated spectra truncated to 1024 complex points under zero-mean Gaussian noise conditions, our implementation used a larger simulated dataset of 30,000 simulated spectra, retained the full spectral input, and incorporated additive, multiplicative, and combined additive–multiplicative noise. This broader training framework may have provided a more complete representation of spectral and noise variability, and hence resulted in improved preservation of the metabolite-containing regions.

Although PM denoising does not require a lengthy training period, its performance depends on the choice of *K*, the diffusion sensitivity parameter. Smaller values of *K* lead to a more rapid decay of the diffusion coefficient, limiting smoothing near sharp spectral variations, while larger values permit stronger smoothing over a wider range of gradient magnitudes. Future work will investigate MRS physics-informed strategies for selecting *K* based on the spectral characteristics of individual metabolites. Such an approach is motivated by the fact that peak amplitudes and linewidths can vary substantially throughout the spectrum, and therefore, a single global value of *K* may not be optimal. As such, an adaptive regional- or metabolite-specific parameter selection may further improve the denoising performance while minimizing the risk of peak distortion.

Future work will also focus on evaluating the performance of PM denoising on a broader range of MRS acquisition techniques. Although the current study focused on denoising conventional PRESS-based acquisitions, PM can be extended to denoise specialized MRS acquisitions such as J-difference-edited, J-resolved, and diffusion-weighted MRS, to help establish its generalizability and utility.

In conclusion, our results demonstrate that Perona-Malik anisotropic diffusion is a promising mathematical framework for denoising MR spectra. While UNet showed a stronger performance under simulated conditions, PM displayed superior performance on in vivo data and avoided the need for computationally expensive model training. These findings support further investigation of PM denoising as a practical mathematical framework for improving MRS spectral quality, particularly in settings where realistic training data are limited or where disease-specific spectral variability makes supervised learning challenging. With further validation across acquisition protocols and clinical applications, PM denoising could become a valuable addition to routine MRS processing pipelines.

## 7 Supplementary

**Figure 8:**
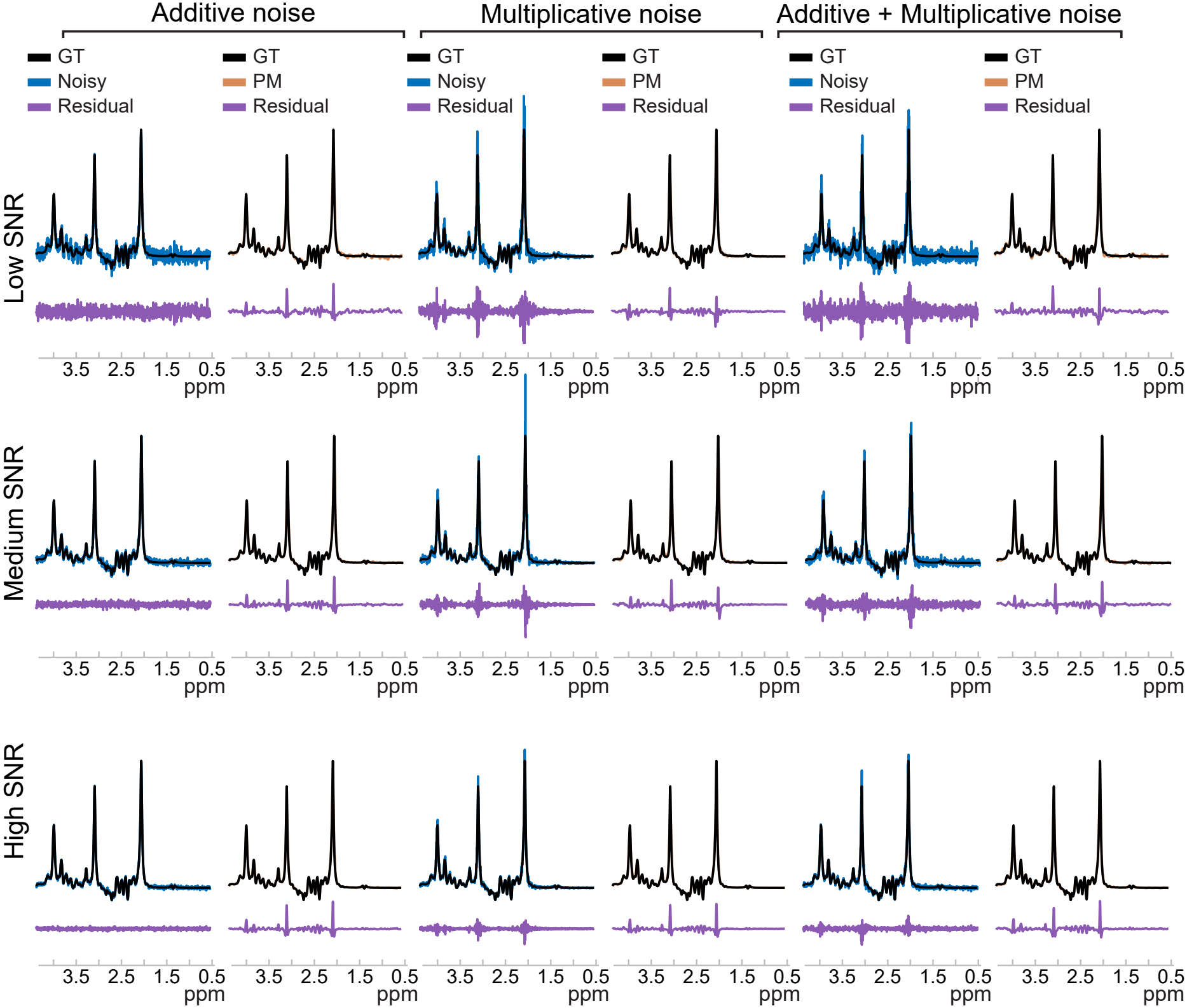
Nine representative simulated TE 64 ms spectra comprising low- (top row), medium- (middle row), and high-apparent SNR (bottom row) conditions. The left panels display the noisy input spectra, while the right panels show the corresponding denoised outputs obtained using the PM method. Quantitative results showed that PM denoising produced reductions in ROI NRMSE for spectra containing multiplicative noise than in spectra with purely additive noise.

**Table 2:** Metabolite concentrations used in the simulated basis set at short TE. For intermediate TE, the same concentrations were used, with 2-hydroxyglutarate (bHG) and cystathionine (Cyst) excluded. Metabolite abbreviations are as follows: 2-hydroxyglutarate (bHG), aspartate (Asp), creatine (Cr), cystathionine (Cyst), gamma-aminobutyric acid (GABA), glucose (Glc), glutamine (Gln), glutamate (Glu), glycine (Gly), glycerophosphocholine (GPC), glutathione (GSH), myo-inositol (Ins), lactate (Lac), N-acetylaspartate (NAA), N-acetylaspartylglutamate (NAAG), phosphocholine (PCh), phosphocreatine (PCr), phosphoethanolamine (PE), scyllo-inositol (Scyllo), and taurine (Tau).

| **Metabolite** | **Concentration (mM)** |
|---|---|
| bHG | 0.87 |
| Asp | 4.84 |
| Cr | 5.70 |
| Cyst | 1.11 |
| GABA | 1.87 |
| Glc | 1.00 |
| Gln | 7.61 |
| Glu | 10.90 |
| Gly | 1.11 |
| GPC | 1.50 |
| GSH | 1.72 |
| Ins | 5.22 |
| Lac | 0.80 |
| NAA | 12.61 |
| NAAG | 1.42 |
| PCh | 1.00 |
| PCr | 4.43 |
| PE | 2.28 |
| Scyllo | 0.13 |
| Tau | 1.58 |

**Table 3:** Spectral linewidths and SNRs for in vivo short and intermediate TE acquisitions. Values are reported as mean ± standard deviation across subjects.

| **Acquisition** | **Linewidth (Hz)** | **SNR** |
|---|---|---|
| Short TE | 5.71 ± 2.44 | 147.29 ± 99.78 |
| Intermediate TE | 6.20 ± 0.80 | 469.89 ± 72.76 |

**Table 4:** Minimum reporting standards in MRS checklist.

| **Hardware** |  |
|---|---|
| Field strength | 3 T |
| Manufacturer | Philips |
| Model (software) | Achieva, software release 5.7.1 |
| RF coil | 32-channel<sup>1</sup>H head coil |
| Additional hardware | N/A |
| **Acquisition** |  |
| Pulse sequence | Short TE: PRESS<br>Intermediate TE: MEGA-PRESS; only edit-OFF transients analyzed |
| Volume of interest (VOI) | Short TE: voxel placement varied with glioma location, identified using FLAIR images; intermediate TE: occipital cortex of healthy adults |
| Nominal VOI size | 27 mL |
| Repetition time (TR) and echo time (TE) | TR = 2 s; short TE = 28.5 ms; intermediate TE = 64 ms |
| Number of averaged spectra | Short TE: 128 transients; intermediate TE: 176 transients |
| Additional parameters | Spectral width: 2000 Hz; 2048 sampling points |
| Water suppression method | VAPOR |
| Shimming method | Second-order projection-based auto-shimming |
| Triggering or motion correction | N/A |
| **Analysis and Data Quality** |  |
| Analysis software | Gannet 3.1, ProFit 1D. |
| Processing steps deviating from refer-ence | Manual phase and global frequency shift correction when needed |
| Output measure | Institutional units |
| Quantification reference | Unsuppressed water |
| Reported variables | SNR (based off the NAA peak), full-width-at-half-max of the fitted Cr peak, normalized root mean square error and bias with respect to the reference spectra |
| Data exclusion criteria | Visual inspection (lack of interpretable spectrum) |
| Sample spectrum | Figure 6 (A) |

